# IterFold-v0.8: Accurate Biomolecular Interaction Prediction for Protein Design and Virtual Cell Modeling

**DOI:** 10.64898/2026.12.12.769985

**Authors:** IterMIX Labs Team, Shihao Xu, Xindong Chen

## Abstract

Protein design and the assembly of cellular machines both depend on the geometry of binding interfaces, yet predicting this geometry accurately from sequence remains challenging. Here we introduce IterFold-v0.8, a biomolecular structure predictor that achieves a top-ranked success rate of 77.4% on the FoldBench antibody–antigen benchmark (DockQ ≥ 0.23), compared with 75.6% for IsoDDE and 70.0% for OpenDDE. IterFold-v0.8 predicts 43.1% of interfaces with high accuracy (DockQ ≥ 0.80), substantially outperforming the other leading models evaluated at this threshold. We used these more accurate interface predictions to guide the *de novo* design of single-domain antibodies (VHHs) against four challenging human G protein-coupled receptors (GPCR), achieving a first-round hit rate of 56.0% (65 of 116 designs). Binding hit rates were approximately 6 times the published Chai-2 rate for CXCR4 and 20 times that for CXCR6, which lacked an experimental structure at the time of design. Large protein assemblies translate molecular interactions into cellular behavior by coordinating the activities of their constituent proteins in space and time. We therefore extended IterFold-v0.8 to reconstruct large protein assemblies from predicted subcomplexes. Compared with published results from Anthropic’s Claude-optimized Big mode, IterFold achieved higher global TM-scores for both the p97 double hexamer (0.982 versus 0.54) and the PA28-capped proteasome (0.995 versus 0.69). Its largest reconstruction captured the architecture of a 216-chain clathrin cage (TM-score 0.852) comprising 183,600 residues, 2.61 times the residue count of the largest system tested in the Big mode study. Starting from these reconstructed assemblies could substantially shorten molecular dynamics sampling times, making local virtual-cell simulations computationally feasible. IterFold-v0.8 thus provides a common molecular interaction foundation for protein design and virtual-cell modeling.

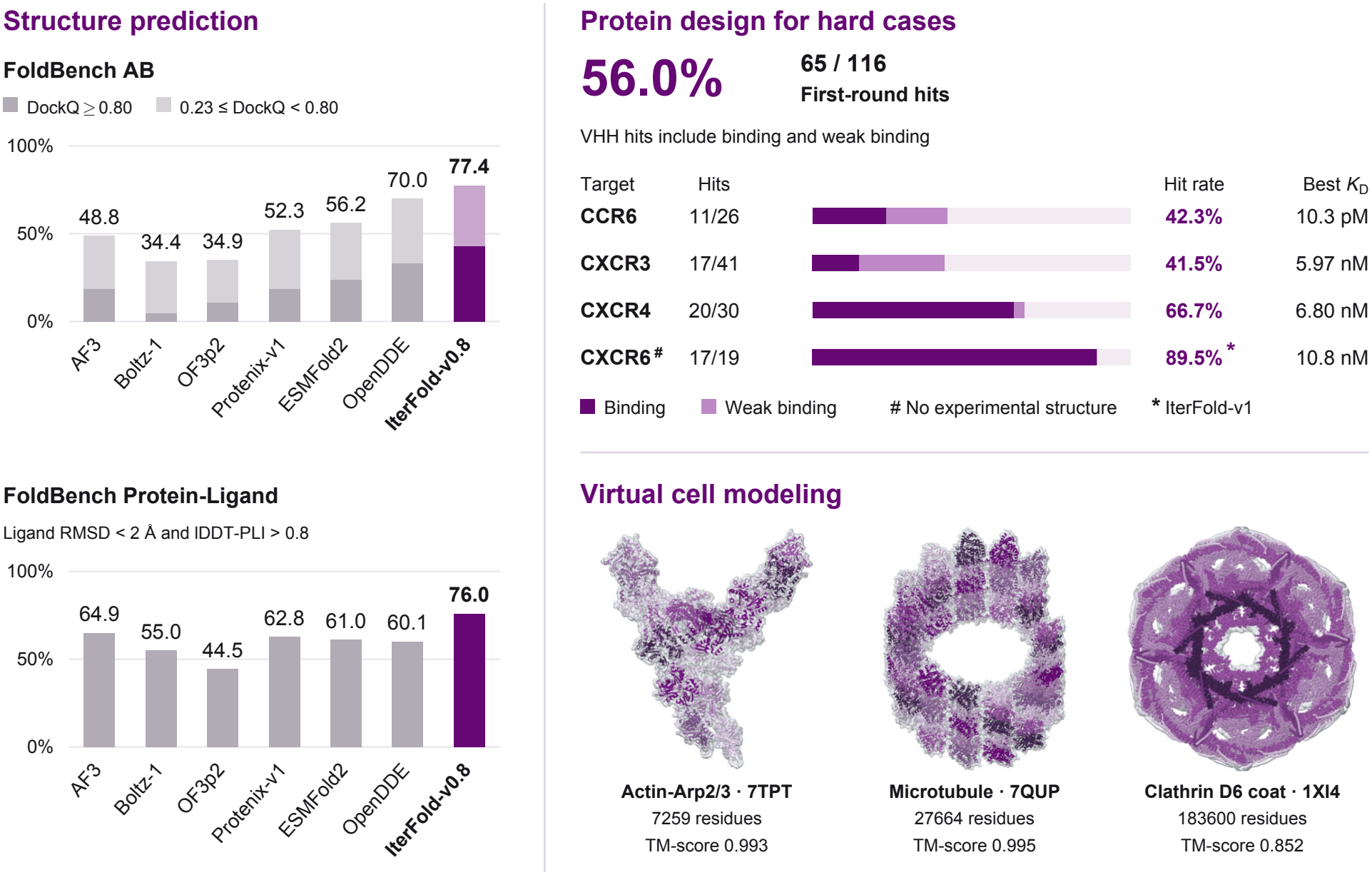

## 1 Introduction

### 1.1 Structure prediction of biomolecular interactions

Biomolecular structure prediction seeks to determine the three-dimensional arrangement of interacting molecules, from ligand poses in binding pockets to the organization of protein subunits in complexes. AlphaFold 3 extended all-atom prediction to complexes of proteins, nucleic acids, and small molecules [1]. Open models, including OpenDDE [18], Boltz-1 [2], Protenix-v1 [3], and Chai-1 [4], have made these predictions widely accessible. Despite these advances, predicting molecular interfaces accurately remains challenging. A binding partner may be placed at the wrong site, or its overall pose may be correct while local atomic contacts differ from those in the experimental structure. Reliable prediction of both binding modes and local interface geometry is therefore important for guiding protein design and reconstructing larger cellular assemblies.

### 1.2 Interface accuracy in protein design

In *de novo* protein design, structural prediction models guide the identification of accessible binding sites and help prioritize candidates for experimental testing. A predicted target structure provides spatial constraints that substantially narrow the search space for binder design. Once candidate sequences have been generated, models of the bound complexes help assess each binder’s placement at the intended epitope and the contacts made by its designed residues [5, 6]. Candidates targeting the same epitope may differ in the geometry of these contacts, making local interface accuracy important for comparing and selecting designs.

Improvements in high-quality structure prediction can have important implications for experimental design outcomes. For example, Chai-2 increased the high-quality prediction rate by 17 percentage points relative to Chai-1 [5]. In a separate *de novo* antibody design campaign, Chai-2 achieved a mean experimental hit rate of 16%, more than 100-fold higher than rates reported for earlier computational methods [5]. The Chai-2 results illustrate how more accurate antibody–antigen structure prediction can substantially increase experimental hit rates in *de novo* antibody design. Evaluating the utility of structure prediction in design therefore requires both benchmarks on known complexes and experimental tests of new designs.

### 1.3 Reconstructing large assemblies for virtual-cell models

Local molecular interfaces also help define the architecture of large cellular assemblies. Structural models of these assemblies can provide starting points for virtual-cell modeling and physical simulations of cell dynamics [9]. Larger structures can be reconstructed from local complexes whose interfaces specify how neighboring subunits fit together [10]. At an actin branch, the orientation of Arp2/3 on the mother filament sets the direction of the daughter filament [11]. In a microtubule, contacts between tubulin subunits must remain compatible both along and across protofilaments [12]. Reconstructing these architectures therefore requires accurate local interfaces and an assembly algorithm that places subunits consistently throughout the larger structure.

### 1.4 IterFold-v0.8 for protein design and cellular assembly

To support these applications, we developed IterFold-v0.8, a biomolecular structure prediction model that incorporates substantial modifications to the AlphaFold 3 architecture [1]. We trained the model on experimental structures available before September 30, 2021, together with a large collection of synthetic training data. On FoldBench-AB [14], 77.4% of top-ranked IterFold-v0.8 predictions achieved acceptable or better antibody–antigen docking accuracy (DockQ ≥ 0.23), and 43.1% reached the high-quality threshold (DockQ ≥ 0.80). On FoldBench Protein–Ligand, 76.0% of top-ranked predictions recovered both the ligand pose and the local interaction geometry, with pocket-aligned ligand RMSD below 2 Å and lDDT-PLI above 0.8.

We integrated IterFold into IterDDE to guide VHH design and candidate selection against four human G protein-coupled receptors (GPCRs). We modeled receptors and candidate VHH–receptor complexes with IterFold-v0.8 for CCR6, CXCR3, and CXCR4 and with the more powerful IterFold-v1 for CXCR6, which lacked an experimental structure at the time of design [13]. Of the 116 designs selected by IterDDE without prior wet-lab screening or optimization, 65 (56.0%) showed binding or weak binding in first-round assays, with hits against all four targets. For CXCR6, 17 of 19 designs (89.5%) showed binding, a hit rate approximately 20 times that of the separate Chai-2 screen (4.3%) [28]. At a larger scale, IterFold-Dock assembled local dimers and trimers predicted by IterFold-v0.8 to successfully recover the architecture of large cellular assemblies, including a 216-chain clathrin cage comprising 183,600 residues (global TM-score 0.852).

## 2 Structure Prediction of Biomolecular Complexes

Accurate complex prediction requires recovery of both the relative arrangement of interacting components and the local geometry of their interface. These requirements are examined for antibody–antigen and protein–ligand complexes, using interface docking accuracy and ligand pose recovery metrics, respectively.

### 2.1 Antibody–Antigen Interface Prediction

Antibody–antigen prediction is particularly sensitive to errors in the placement of the antibody relative to the antigen. A prediction may miss the epitope or place the antibody at the correct epitope in an incorrect orientation, producing a substantially different interface. Performance is therefore considered across three benchmark collections: FoldBench-AB, AF3-AB, and IterFold-AB-26 (Figure 1). FoldBench-AB contains 172 antibody–antigen interfaces from 113 Protein Data Bank (PDB) entries [14], and AF3-AB is the antibody–antigen test set introduced with AlphaFold 3 [1]. IterFold-AB-26 was assembled by applying the PXMeter-AB-22to25 curation procedure [3, 15] to PDB entries released between January 1, 2026 and October 31, 2026. SAbDab chain annotations identify antibody chains and their non-antibody protein partners in the low-homology set. The resulting collection contains 157 interface clusters from 149 PDB entries.

**Figure 1.**
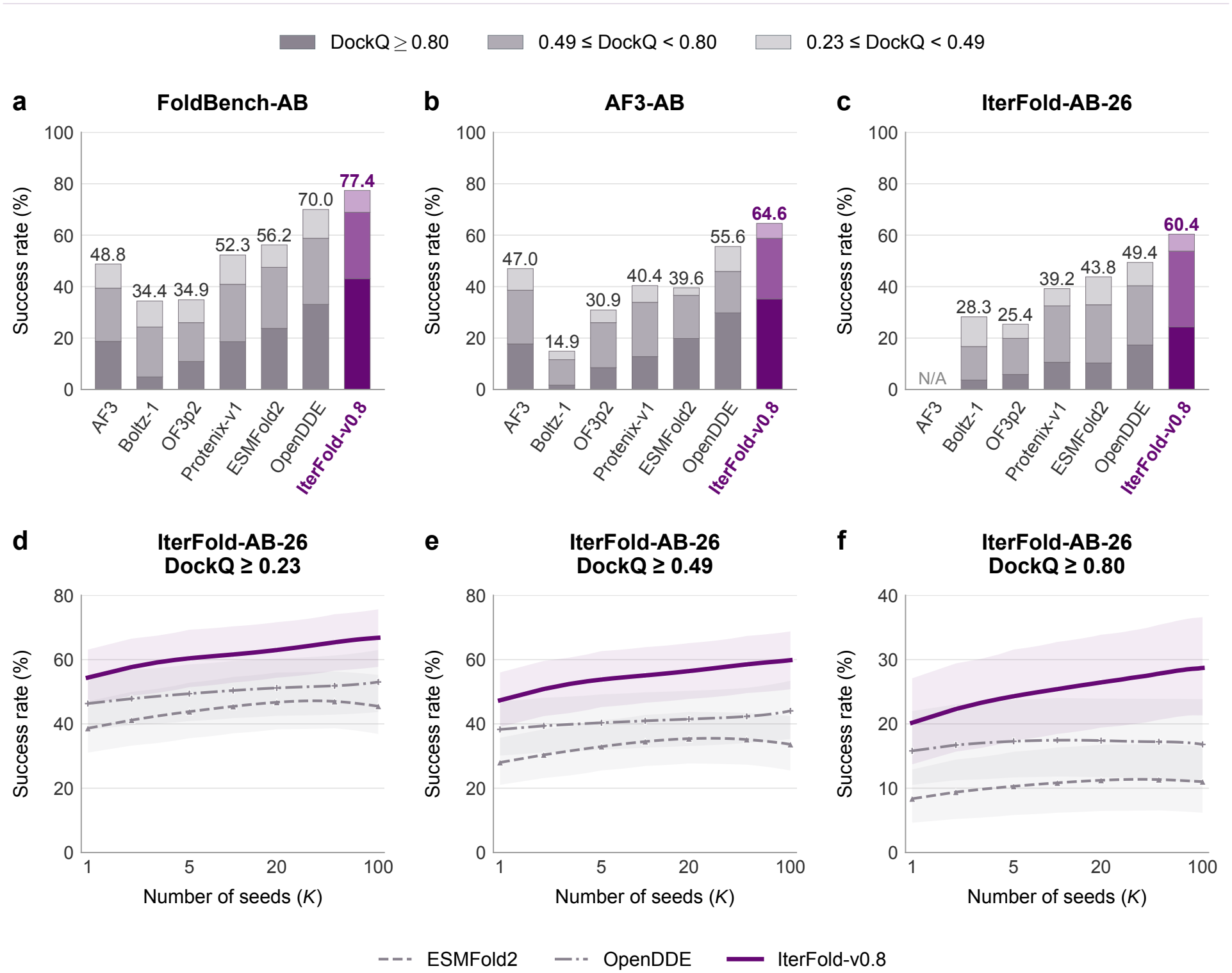
Antibody–antigen interface prediction performance. **(a)**–**(c)** Top-ranked success rates across FoldBench-AB, AF3-AB, and IterFold-AB-26, respectively. Stacked bars represent mutually exclusive interface quality tiers defined by DockQ thresholds of 0.23, 0.49, and 0.80. **(d)**–**(f)** Top-ranked success rates on IterFold-AB-26 as a function of sampling budget (1–100 seeds). Shaded regions indicate 95% confidence intervals.

DockQ provides the primary measure of antibody–antigen interface quality. It combines the fraction of native contacts recovered (Fnat), interface RMSD (iRMSD), and the RMSD of the docked partner after receptor alignment (LRMSD) [7, 8]. Results are reported as success rates at DockQ ≥ 0.23, DockQ ≥ 0.49, and DockQ ≥ 0.80, corresponding to acceptable or better, medium or better, and high quality, respectively. In Figure 1a–c, stacked bar segments represent mutually exclusive quality tiers, while the total bar height represents the success rate at DockQ ≥ 0.23.

The IterFold-v0.8 results in Figure 1a–c use five candidate structures per seed and 25 seeds per target. To estimate performance under the five-seed budget used in FoldBench [14], each bootstrap replicate draws five seeds from this pool. The candidates generated by those five seeds are combined for each target, and the highest-ranked candidate is used to calculate success at each DockQ threshold. The reported success rates are averaged across the bootstrap replicates.

The baseline values in Figure 1a,b come from the corresponding published evaluations. For Figure 1a, the ESMFold2 results are taken from the Mol-1 report [16], the OpenDDE results from its technical report [18], and the remaining baseline values from the Protenix-v2 report [17]. For Figure 1b, ESMFold2 results are taken from Mol-1 [16], while the remaining baseline values are taken from AnewDDE [19]. The models in Figure 1c were evaluated in-house.

On FoldBench-AB, 77.4% of top-ranked IterFold-v0.8 predictions reach the acceptable threshold, exceeding the 75.6% success rate reported by IsoDDE [21] and the 70.0% reported for OpenDDE, one of the most advanced open-source structure prediction models. The advantage is larger at the high-quality threshold, where 43.1% of IterFold-v0.8 predictions reach DockQ ≥ 0.80, compared with 33.1% for OpenDDE (Figure 1a). At this threshold, IterFold-v0.8 exceeds OpenDDE by 5.4 percentage points on AF3-AB (35.2% versus 29.8%) and 7.0 points on IterFold-AB-26 (24.3% versus 17.3%). On IterFold-AB-26, the acceptable-threshold success rate is also 11.0 points higher than that of OpenDDE, at 60.4% versus 49.4% (Figure 1b,c). Across all the three benchmarks, a larger fraction of IterFold-v0.8’s top-ranked predictions closely match the experimental antibody–antigen interface.

While the preceding IterFold-v0.8 results use a fixed sampling budget, Figure 1d–f compares the success rates of IterFold-v0.8, OpenDDE, and ESMFold2 on IterFold-AB-26 as the number of seeds increases from 1 to 100. Each seed produces five candidate structures. For a target evaluated with *K* seeds, the 5*K* candidates are pooled and the highest-ranked structure is scored. IterFold-v0.8 achieves the highest success rate among the evaluated models at each sampling budget. Increasing the number of seeds from 1 to 100 raises its success rate from 54% to 67% at DockQ ≥ 0.23, from 47% to 60% at DockQ ≥ 0.49, and from 20% to 29% at DockQ ≥ 0.80.

The structural overlays in Figure 2 show how closely the predicted antibody reproduces the experimental docking pose. After alignment on the experimental antigen, the IterFold-v0.8 antibody occupies the experimentally observed epitope and closely matches the orientation of the experimental antibody in 8W90, 8TS0, and 21RN. The OpenDDE predictions are displaced from the reference pose in these examples. Across the five scored interfaces, DockQ ranges from 0.813 to 0.949 for IterFold-v0.8 and from 0.006 to 0.057 for OpenDDE. These results demonstrate the high accuracy of IterFold-v0.8 in identifying antibody binding sites and predicting the overall docking orientation.

**Figure 2.**
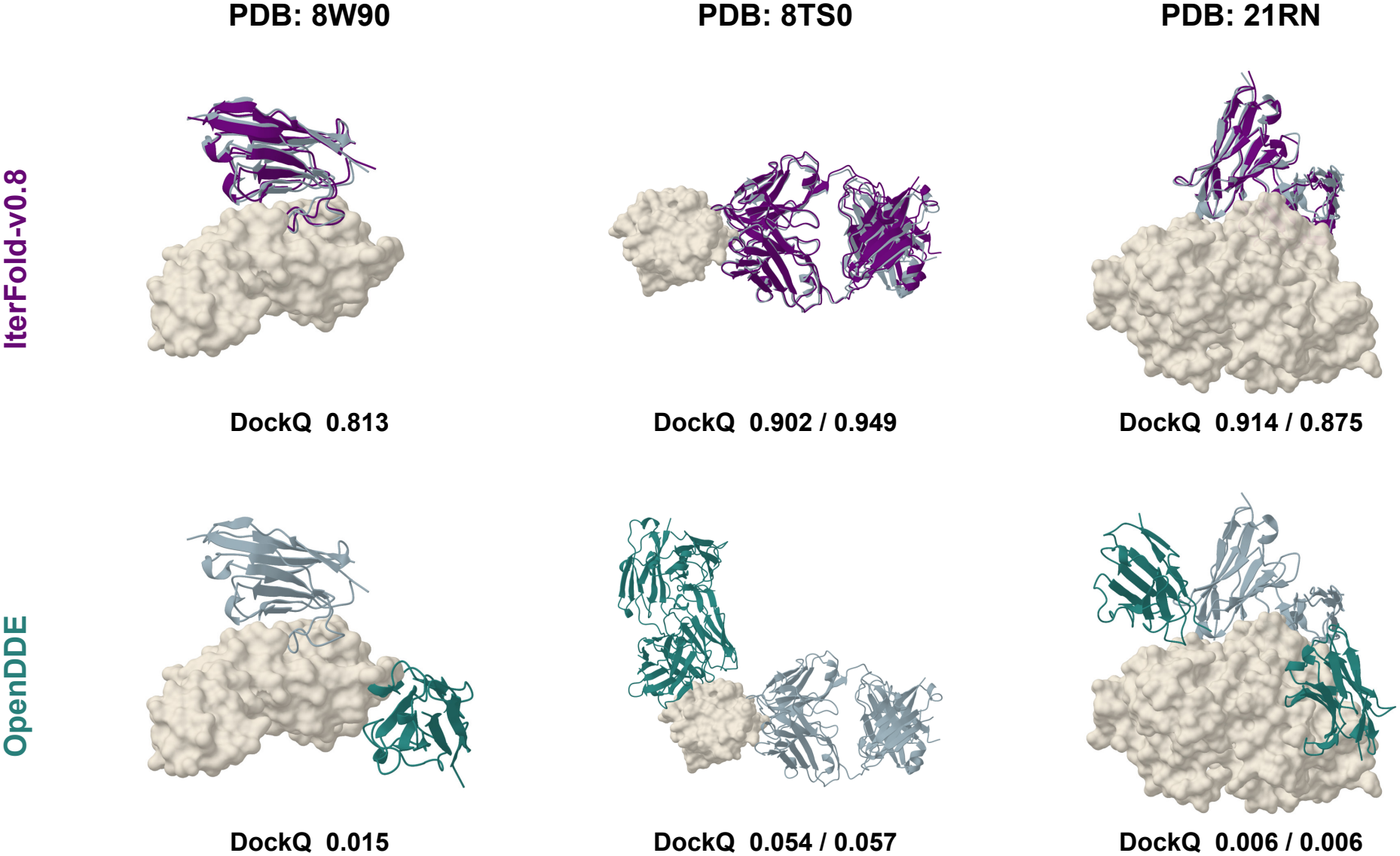
Antibody binding-site localization and relative orientation. IterFold-v0.8 predictions (top, purple) and OpenDDE predictions (bottom, teal) are superimposed on the experimental structures after alignment on the antigen (beige surface). The experimental antibody is shown in blue-gray. DockQ scores are reported for one interface in 8W90 and two interfaces each in 8TS0 and 21RN.

Even when the binding site is correctly identified, predictions can differ in how closely they reproduce the local interface geometry. In 7UA2, 8AOK, and 8FDD, both methods place the antibody at the experimental binding site (Figure 3). Across the four scored interfaces, IterFold-v0.8 reproduces the local interface more closely, with lower iRMSD and higher DockQ than OpenDDE in each case. In 8AOK, for example, the iRMSD is 0.807 Å and DockQ is 0.867 for IterFold-v0.8, compared with 1.799 Å and 0.575 for OpenDDE. These results demonstrate the high accuracy of IterFold-v0.8 in reconstructing local antibody–antigen interface geometry.

**Figure 3.**
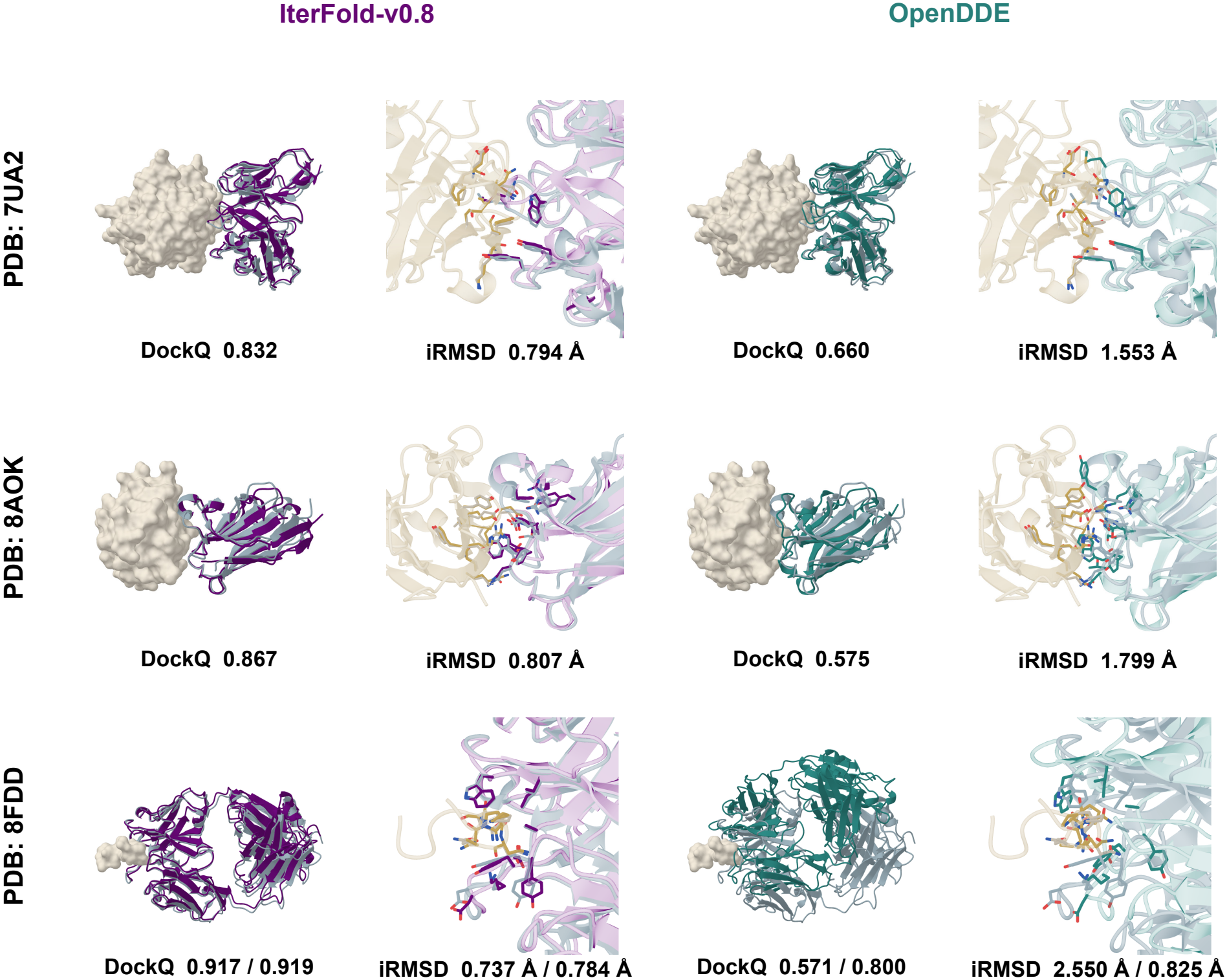
Local interface geometry of antibody–antigen complexes. Each row shows a representative complex, with a whole-complex structural overlay and a close-up of the interface. Predicted antibodies are shown for IterFold-v0.8 (left, purple) and OpenDDE (right, teal). The experimental antibody is shown in blue-gray, and the antigen in beige. Labels indicate DockQ and interface RMSD (iRMSD, Å). The two sets of values for 8FDD correspond to its two scored interfaces.

### 2.2 Protein–Ligand Structure Prediction

For protein–ligand complexes, accurate prediction requires both correct ligand placement within the binding pocket and recovery of the local protein–ligand interaction geometry. FoldBench defines a successful prediction using a joint criterion of pocket-aligned ligand RMSD below 2.0 Å and local distance difference test score for protein–ligand interactions (lDDT-PLI) above 0.8 [14]. Under this criterion, the in-house IterFold-v0.8 evaluation gives a joint success rate of 76.0%, compared with 64.9% for AlphaFold 3 (Figure 4a). In a separate FoldBench evaluation using the same two thresholds, the IsoDDE team reported a success rate of 76.0% [21]. In Figure 4a, the ESMFold2 value comes from its evaluation with multiple sequence alignments [20], and the remaining comparator values come from the AnewDDE report [19].

**Figure 4.**
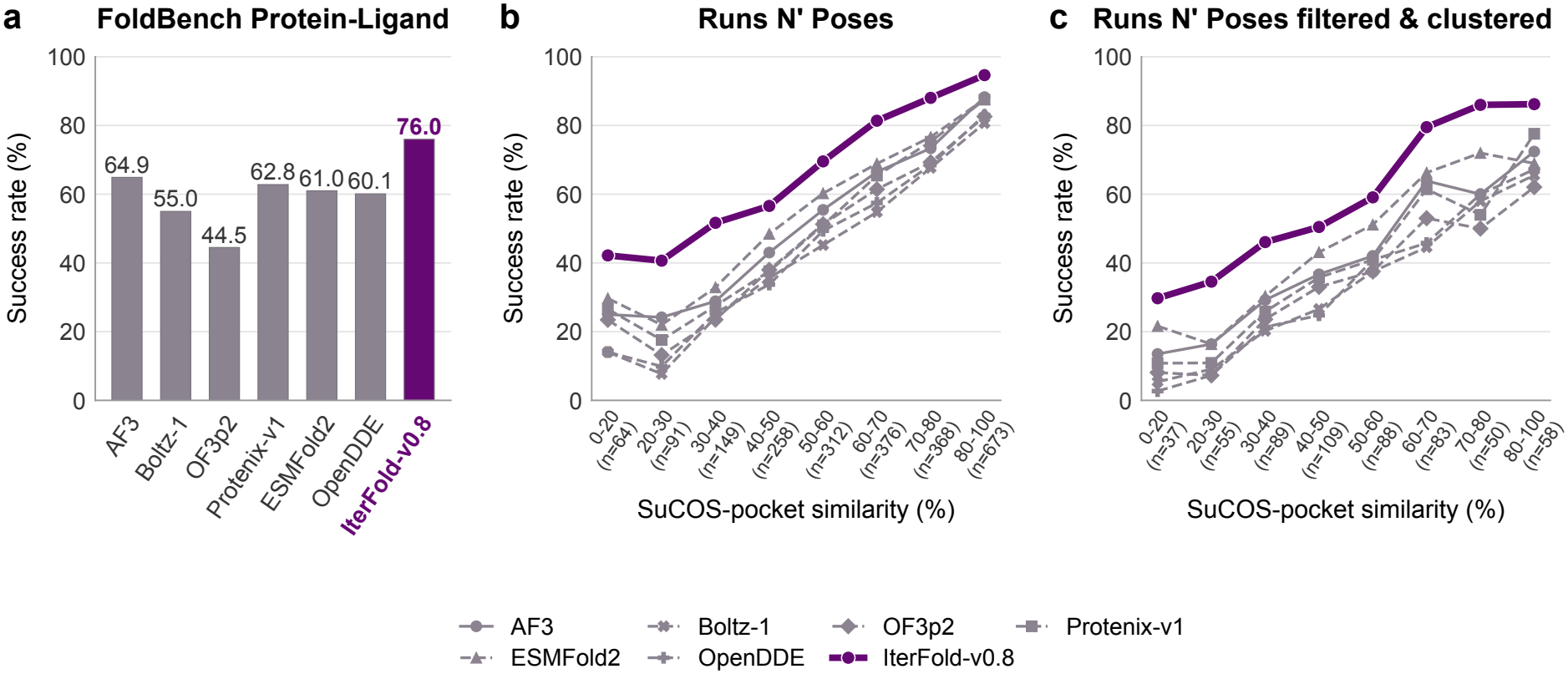
Protein–ligand pose prediction performance. **(a)** Top-ranked joint success rates on FoldBench. Success requires both pocket-aligned ligand RMSD below 2.0 Å and lDDT-PLI above 0.8. **(b), (c)** Success rates across ligand–pocket similarity bins in the full Runs N’ Poses cohort (2,291 ligand instances) and its filtered, clustered subset (569 instances), respectively. Numbers below the bins indicate sample sizes.

The aggregate success rate on FoldBench does not by itself show how predictions behave when test ligands and pockets differ from previously represented systems. Runs N’ Poses addresses this question by grouping ligand instances according to similarity to reference complexes, using ligand shape and chemical-feature overlap (SuCOS) together with binding-pocket coverage [22]. The evaluation considered 2,291 instances in the full cohort and 569 in the filtered, clustered subset. The latter retains representatives of ligand systems with fewer than 100 analogous reference systems after clustering by SuCOS–pocket similarity [22, 23]. In both cohorts, success requires a top-ranked prediction to have pocket-aligned ligand RMSD below 2.0 Å and lDDT-PLI above 0.8. Results for AlphaFold 3, Boltz-1, OpenFold3-preview2, and Protenix-v1 come from the public OpenFold3-preview2 evaluation data [23]. ESMFold2, OpenDDE, and IterFold-v0.8 were evaluated in-house.

IterFold-v0.8 meets the joint success criterion for 1,771 of 2,291 ligand instances (77.3%) in the full Runs N’ Poses cohort and 337 of 569 instances (59.2%) in the filtered, clustered subset. The corresponding success rates for ESMFold2 are 66.9% and 46.9%, respectively. Within the filtered subset, the IterFold-v0.8 success rate is 29.7% in the lowest-similarity bin (0–20%, 37 instances) and 86.2% in the highest-similarity bin (80–100%, 58 instances). IterFold-v0.8 achieves the highest success rate among the evaluated models in every similarity bin in both cohorts (Figure 4b,c), indicating that its advantage extends to ligand–pocket pairs with relatively few analogues in the reference set.

To further compare the accuracy of ligand placement and local protein–ligand interaction geometry, we examined three representative complexes (Figure 5). For 8Q0T, 5SJU, and 8CJK, IterFold-v0.8 predicts ligand RMSDs of 0.20, 0.57, and 0.91 Å, respectively, with corresponding lDDT-PLI scores of 0.990, 0.957, and 0.918. For the same complexes, ESMFold2 gives ligand RMSDs of 12.95, 8.84, and 6.94 Å and lDDT-PLI scores of 0.114, 0.228, and 0.420, respectively. In all three examples, IterFold-v0.8 recovers the experimental ligand pose to within 1 Å while closely reproducing the local protein–ligand interaction geometry. These results demonstrate the high accuracy of IterFold-v0.8 in predicting ligand poses and reproducing local protein–ligand interaction geometry.

**Figure 5.**
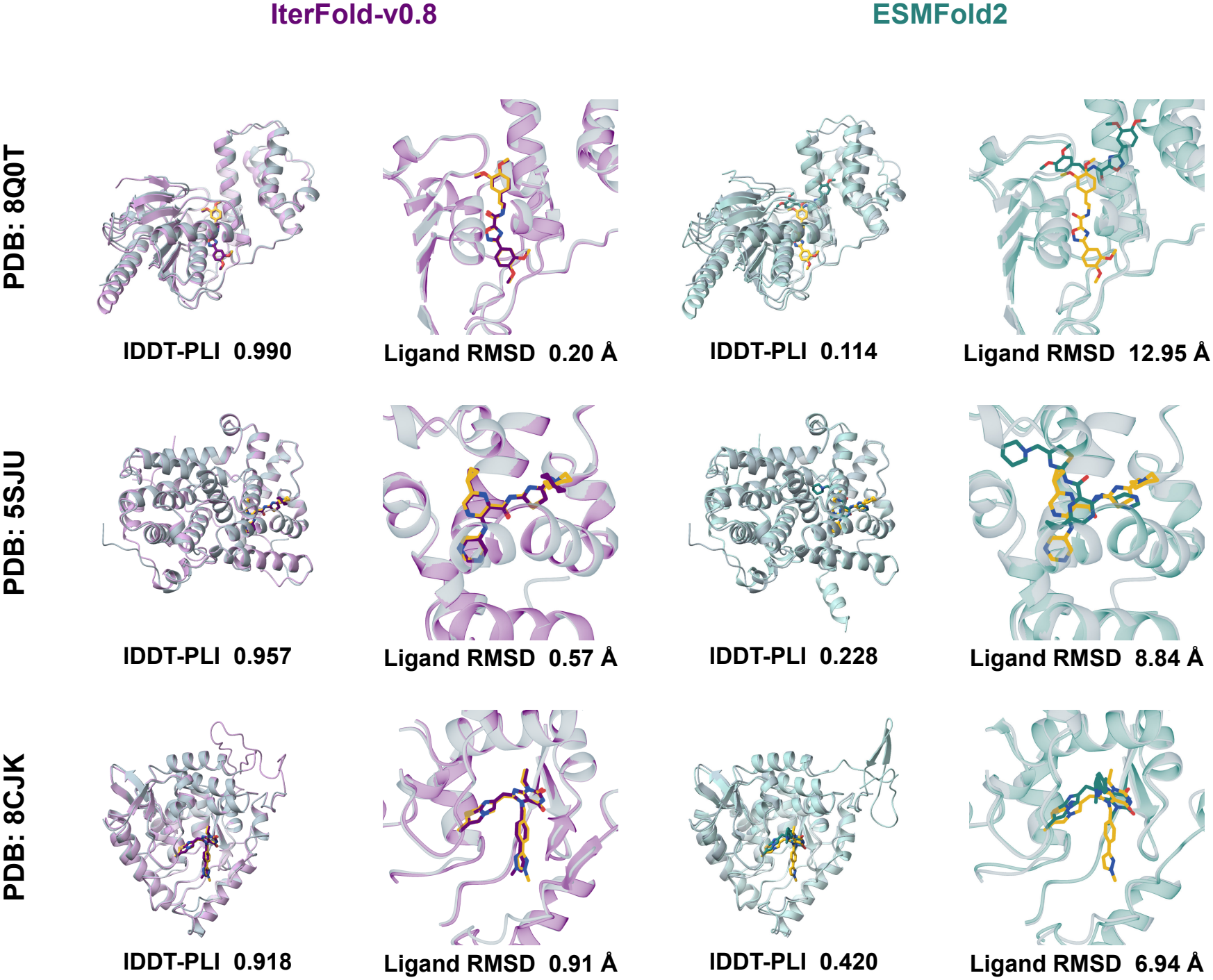
Comparison of predicted and experimental ligand poses. Rows show 8Q0T, 5SJU, and 8CJK from top to bottom. Each row shows a whole-complex view and a close-up of the ligand-binding pocket for IterFold-v0.8 (left, purple) and ESMFold2 (right, teal). Predicted structures are superimposed on the experimental reference, whose protein is shown in gray and ligand carbon atoms in gold.

## 3 De novo antibody design with IterDDE

To evaluate the utility of IterFold in *de novo* antibody design, we integrated it into our drug design engine, IterDDE, and designed VHHs against four human GPCRs (CCR6, CXCR3, CXCR4, and CXCR6). This section first evaluates IterAffinity, the affinity predictor in IterDDE, on experimentally measured changes in binding free energy (ΔΔ*G*). It then describes the VHH design and candidate selection workflow, and finally presents the experimental validation of the designed VHHs.

### 3.1 Evaluation of IterAffinity for binding free-energy prediction

We evaluated IterAffinity on SKEMPI 2.0 [24] using 7,085 mutation records from 348 protein complexes. During threefold cross-validation, we kept all variants of a given complex in the same fold. For 20 mutation records in 2NZ9, the correlations between predicted and measured changes in binding free energy (ΔΔ*G*) were Spearman’s *ρ* = 0.84 and Pearson’s *r* = 0.96 (Figure 6a).

**Figure 6.**
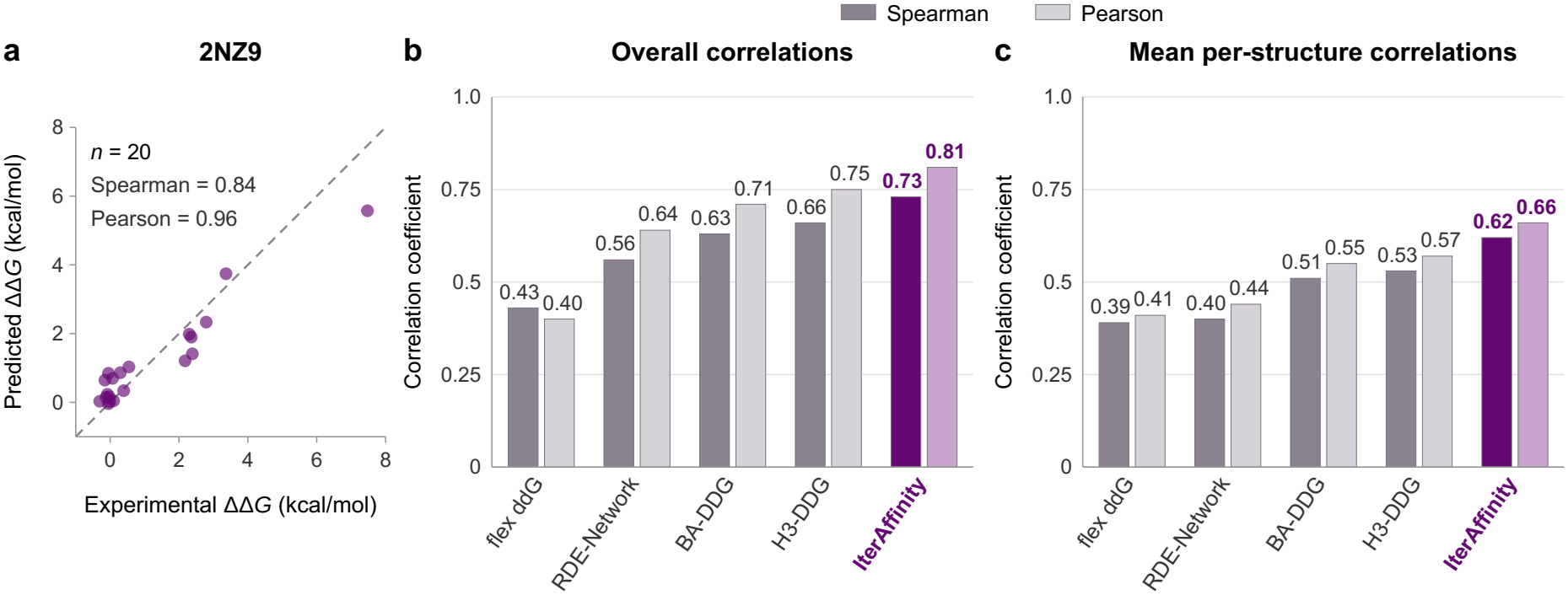
Mutation-induced changes in binding free energy on SKEMPI 2.0. **(a)** Predicted versus measured ΔΔ*G* for 20 mutation records in PDB 2NZ9. The dashed line indicates equality. **(b)** Correlations across mutation records within each test fold. **(c)** Mean per-structure correlations for complexes with at least 10 mutation records, with equal weight given to each complex within a fold. In **(b)** and **(c)**, bars show threefold means for Spearman’s *ρ* (dark) and Pearson’s *r* (light).

We followed the threefold evaluation protocol of H3-DDG [25]. For overall correlations, we pooled mutation records within each held-out fold, calculated the correlations within that fold, and averaged the three fold-level correlations (Spearman’s *ρ* = 0.73, Pearson’s *r* = 0.81; Figure 6b). For per-structure correlations, we calculated *ρ* and *r* for each complex with at least 10 records, averaged them across complexes within each fold, and then averaged the three fold means (*ρ* = 0.62, *r* = 0.66; Figure 6c). The flex ddG [26] scores were taken from Mo et al. [27], and the RDE-Network, BA-DDG, and H3-DDG scores from Xu et al. [25]. These results show that IterAffinity, the affinity predictor in IterDDE, captures experimentally measured changes in binding free energy both across the held-out dataset and within individual protein complexes.

### 3.2 De novo VHH design and candidate selection

The extracellular regions of the four human GPCR targets offer a limited surface for antibody binding and can adopt different conformations [28]. We used predicted receptor structures to identify accessible epitopes for VHH design. For CCR6, CXCR3, and CXCR4, we modeled the receptors and candidate VHH–receptor complexes with IterFold-v0.8. Because no experimental structure of human CXCR6 was available at the time of design [13], we used the more advanced IterFold-v1 to model this receptor and evaluate candidate VHH–CXCR6 complexes.

In silico, IterFold was utilized to predict VHH–GPCR complexes, yielding credible structural configurations characterized by high ipSAE (>0.7) and pLDDT values (>80), as illustrated in Figure 7. The designed VHH sequences were first evaluated via IterFold to assess the plausibility of the interaction interface. Candidates were then prioritized by their interface geometric compatibility and physics-based energetic assessment. Prior to biophysical screening, each candidate underwent developability assessment across both sequence and structural levels. Sequences were required to exhibit optimal isoelectric points (pI) alongside moderate CDR aromaticity and apolarity to preclude downstream liabilities such as poor solubility, aggregation, polyreactivity, and off-target binding. At the structural level, surface hydrophobicity was quantified on the receptor-extracted VHH structures via the spatial aggregation propensity (SAP) of CDR residues at 5 and 10 Å radii, alongside the area of the largest contiguous hydrophobic patch formed by solvent-exposed CDR residues. Sequences exhibiting elevated liability risks were filtered out, ensuring the feasibility of the final designs for experimental validation.

**Figure 7.**
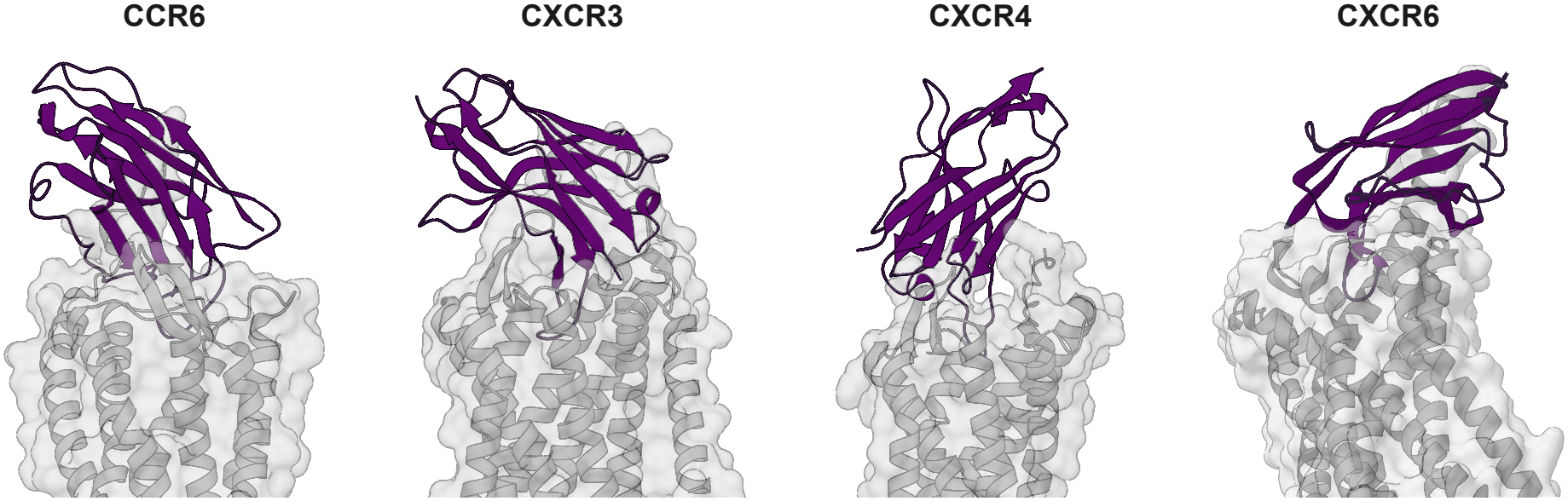
Predicted binding poses of designed VHHs on four human GPCRs. Each panel shows a designed VHH (purple) bound to its modeled receptor (gray). From left to right, the receptors are CCR6, CXCR3, CXCR4, and CXCR6. The CXCR6 pose was predicted with IterFold-v1.

### 3.3 Experimental validation of de novo VHH designs against four GPCRs

Overall, a total of 116 final designs targeting the four GPCRs were subjected to first-round expression and purification trials, none of which had undergone prior experimental screening or optimization.

For CCR6, CXCR3, and CXCR4, we used biolayer interferometry (BLI) with Protein A biosensors and 500 nM receptor and report the final assay calls. The BLI screening thresholds were <0.02 nm for no binding, 0.02–0.1 nm (inclusive) for weak binding, and >0.1 nm for binding. The 0.1 nm cutoff follows the response-amplitude criterion used by Chai-2, which measured the response above background and also required a binding-like sensorgram and a signal more than three times background [5]. For CXCR6, we measured its binding by surface plasmon resonance (SPR) and classified responses above 20 response units (RU) as binding. All submitted designs were included in the denominators, while assay controls were excluded.

First-round testing identified binders against all four GPCRs. Of the 116 designs, 48 (41.4%) were classified as binding and 17 as weak binding, yielding a total of 65 screen-positive designs (56.0%) across the four targets (Figure 8). In the BLI screens, 6 of 26 CCR6 designs (23.1%), 6 of 41 CXCR3 designs (14.6%), and 19 of 30 CXCR4 designs (63.3%) were classified as binders. An additional 5 CCR6 designs, 11 CXCR3 designs, and 1 CXCR4 design showed weak binding. For CXCR6, SPR identified 17 binders among the 19 designs tested (89.5%) (Figure 8a). For most VHHs with measured affinities, the dissociation constants (*K*_D_) fell between tens of picomolar and tens of nanomolar. The optimal *K*_D_ values measured by BLI were 10.3 pM for CCR6, 5.97 nM for CXCR3, and 6.80 nM for CXCR4. For CXCR6, the optimal *K*_D_ measured by SPR was 10.8 nM.

**Figure 8.**
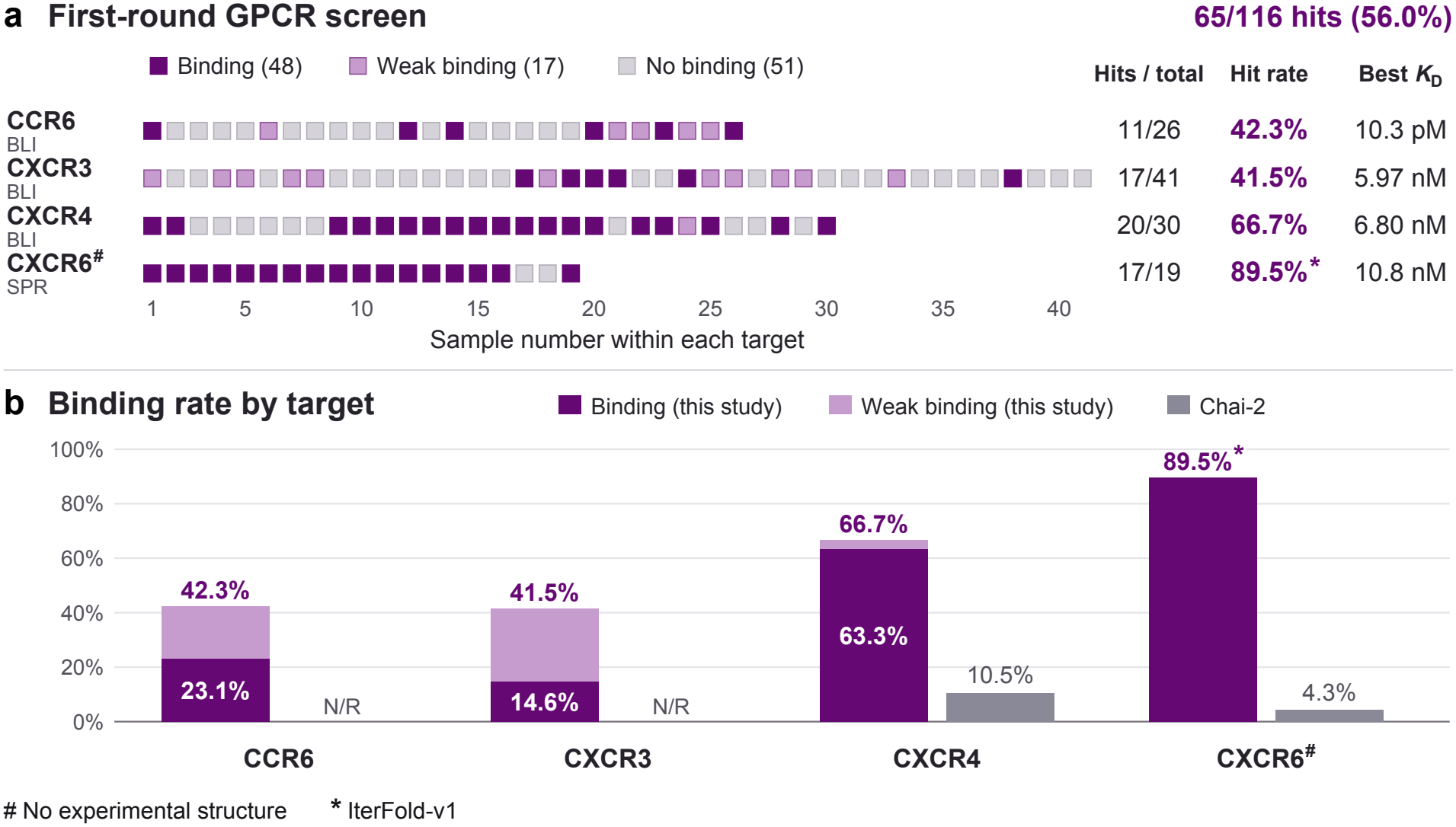
First-round binding screens of designed VHHs. **(a)** Each square represents one design. Binding and weak binding both count as hits (65/116). Best *K*_D_ denotes the lowest dissociation constant measured for each target. **(b)** Dark purple indicates binding and light purple indicates additional weak binding; the total height of each stacked bar gives the hit rate. CCR6, CXCR3, and CXCR4 were tested by BLI and CXCR6 by SPR. Gray bars show Chai-2 hit rates from a separate VLP ELISA [28]. N/R denotes an unreported rate.

In a separate GPCR campaign, Chai-2 reported binding for 2 of 19 CXCR4 designs (10.5%) and 1 of 23 CXCR6 designs (4.3%) [28]. The corresponding binding rates in our screens were 63.3% for CXCR4 by BLI and 89.5% for CXCR6 by SPR (Figure 8b). The first-round binding hit rates for IterDDE designs were approximately 6 times the published Chai-2 rate for CXCR4 and 20 times that for CXCR6.

## 4 Reconstructing cellular assemblies from local interactions

To reconstruct large cellular assemblies, we developed IterFold-Dock to assemble local complexes predicted by IterFold-v0.8 into larger structures. Figure 9 illustrates nine examples spanning three functional classes in their cellular context [29]: molecular machines involved in protein folding, remodeling, and degradation; membrane protein complexes mediating ion transport; and macromolecular assemblies that organize the cytoskeleton and support intracellular transport. Figure 10 compares each reconstructed assembly with its experimental structure.

**Figure 9.**
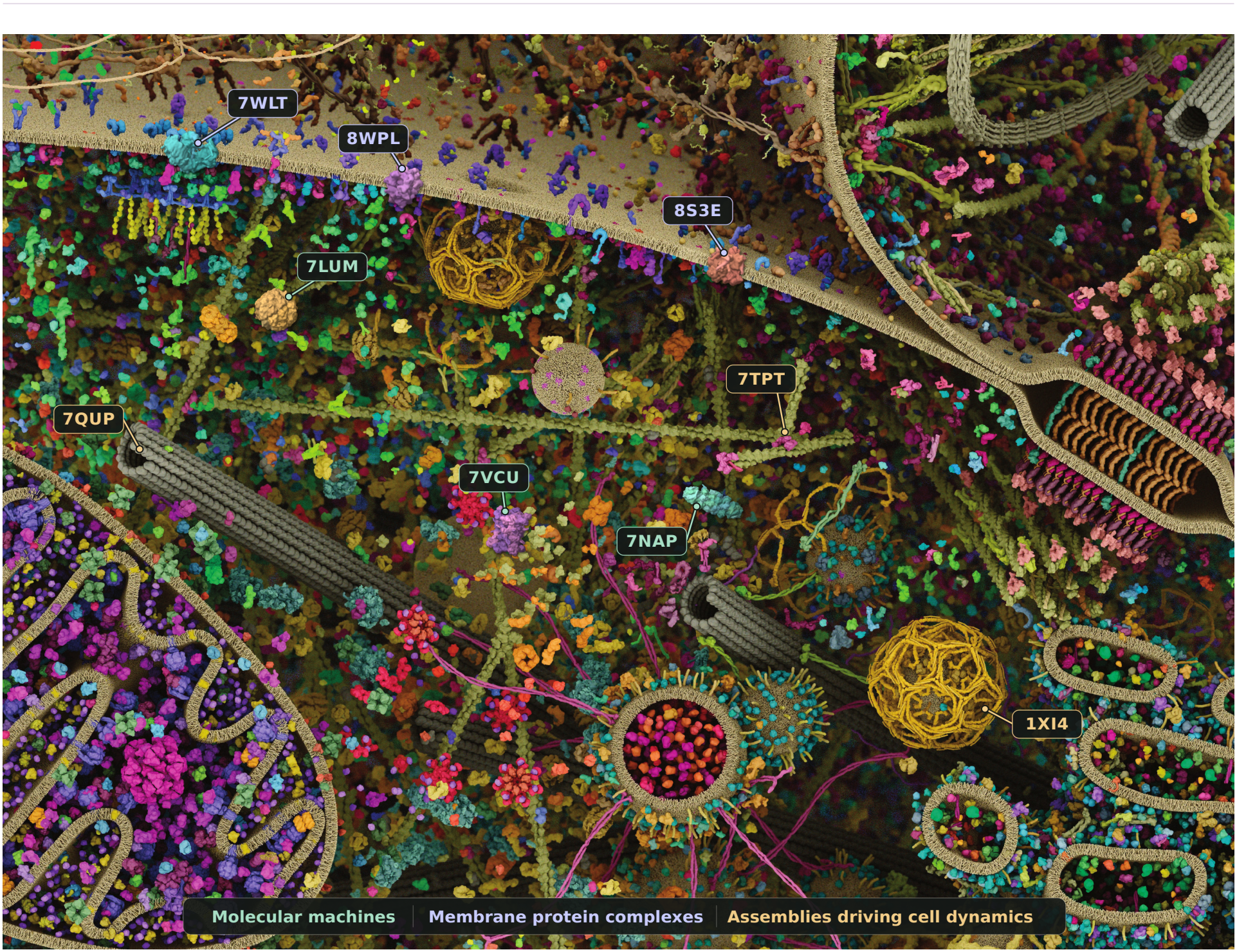
Cellular locations of nine reconstructed assemblies. PDB labels are colored by functional class. Molecular machines include TRiC (7LUM), p97 (7VCU), and the PA28-capped proteasome (7NAP). Membrane protein complexes include PIEZO1 (7WLT), TRPC1/TRPC4 (8WPL), and BK/Slo1–LRRC26 (8S3E). Assemblies driving cell dynamics include an actin–Arp2/3 branch junction (7TPT), a microtubule (7QUP), and a clathrin coat (1XI4). Cellular artwork adapted from an illustration courtesy of Cell Signaling Technology, Inc. (www.cellsignal.com).

**Figure 10.**
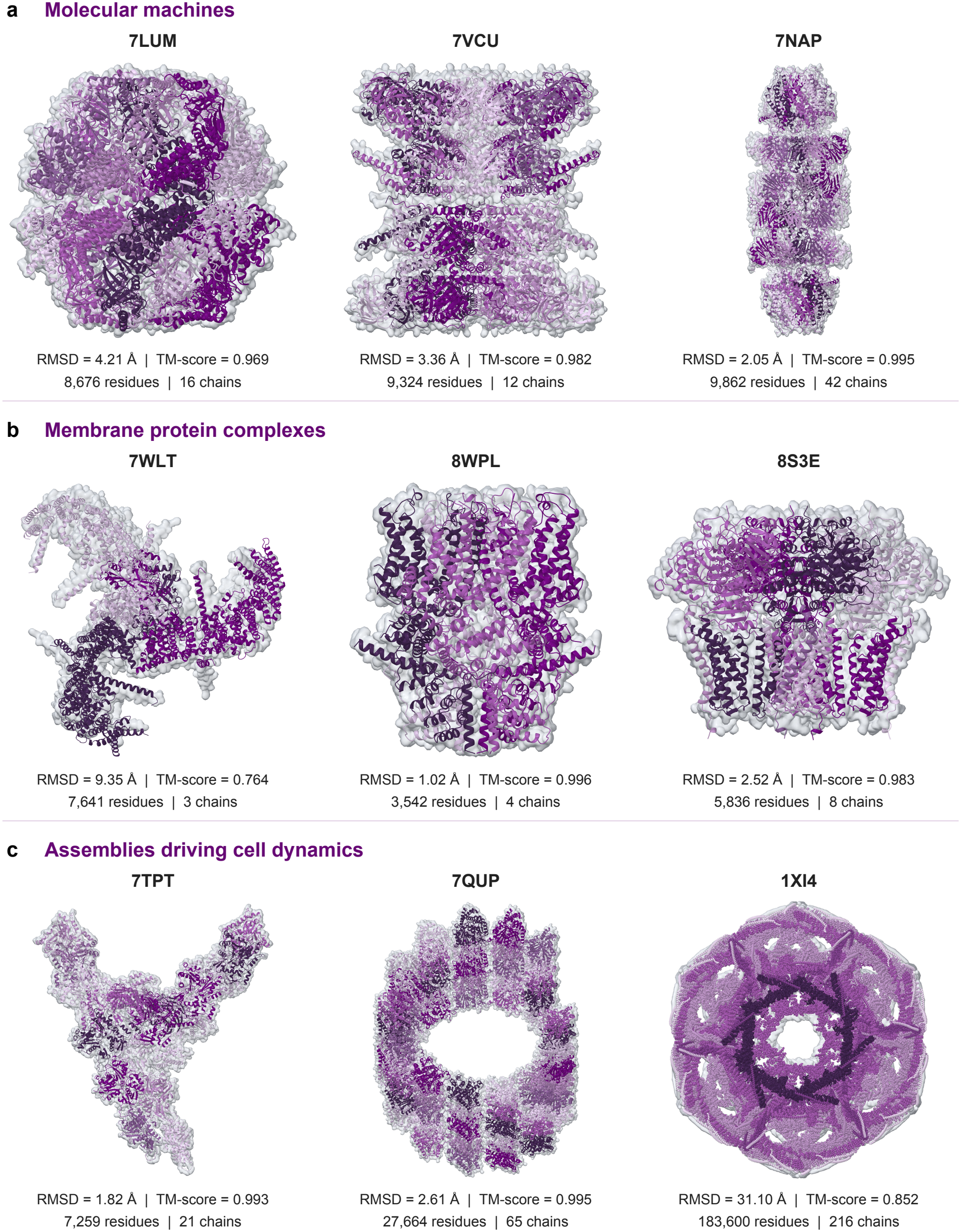
IterFold-Dock reconstructions superposed on experimental structures. Purple ribbons show IterFold-Dock reconstructions, and light gray surfaces show experimental structures. From left to right, the rows show **(a)** TRiC, p97, and the PA28-capped proteasome; **(b)** PIEZO1, TRPC1/TRPC4, and BK/Slo1–LRRC26; and **(c)** an actin–Arp2/3 branch junction, a microtubule, and a clathrin coat. PDB IDs match those in Figure 9. Each overlay gives the global RMSD (Å), TM-score, and numbers of residues and chains.

### 4.1 Assembly from dimer and trimer predictions

IterFold-Dock assembles large complexes from dimer and trimer structures predicted by IterFold-v0.8. Dimer predictions describe pairwise subunit arrangements, whereas trimer predictions capture the relative geometry of adjacent interfaces within a common structural frame. IterFold-Dock aligns shared subunits across these predictions to position additional subunits within the growing assembly. Candidate placements are evaluated based on model scores and their compatibility with the existing structure, with steric clashes taken into account. As assembly proceeds, structure prediction is iteratively performed to refine selected multimers. For complexes that exceed the memory capacity of a single GPU, large tensors are partitioned across multiple GPUs to enable joint inference.

We applied this assembly strategy to a diverse set of large biomolecular systems, spanning molecular machines, membrane protein complexes, and higher-order assemblies driving cell dynamics. These examples illustrate the applicability of IterFold-Dock across distinct structural architectures and biological functions.

### 4.2 Molecular machines

Molecular machines perform essential cellular tasks, including protein folding, remodeling, and degradation. The TRiC chaperonin (PDB 7LUM) helps cytosolic proteins fold into their native conformations [30]. The p97 ATPase (PDB 7VCU) extracts and unfolds ubiquitinated proteins from larger complexes [31]. The PA28-capped proteasome (PDB 7NAP) regulates substrate entry into the 20S core, where substrates are cleaved into peptides [32].

IterFold-Dock reconstructed the overall architectures of 7LUM, 7VCU, and 7NAP, with RMSDs of 4.21, 3.36, and 2.05 Å and TM-scores of 0.969, 0.982, and 0.995, respectively (Figure 10a). For comparison, Anthropic’s Claude-optimized Big mode reported TM-scores of 0.54 for 7VCU using OpenBind-0 and 0.69 for 7NAP using Protenix-v2 [41]. For both structures, IterFold-Dock achieved higher global TM-scores than those reported for Anthropic’s Claude-optimized Big mode.

### 4.3 Membrane protein complexes

Membrane protein complexes mediate ion transport across cellular membranes and translate mechanical and chemical cues into cellular responses. PIEZO1 (PDB 7WLT) converts mechanical force on the membrane into ion flow [33]. The TRPC1/TRPC4 channel (PDB 8WPL) preferentially conducts monovalent cations and comprises one TRPC1 and three TRPC4 subunits [34]. The BK channel (PDB 8S3E) conducts potassium in response to voltage and intracellular calcium. Four LRRC26 auxiliary subunits allow its four Slo1 pore-forming subunits to open at lower voltages [35].

Of the three membrane protein complexes, the reconstructed trimeric PIEZO1 channel showed the largest deviation from the experimental structure (RMSD 9.35 Å, TM-score 0.764). This deviation may be attributable, at least in part, to the absence of the membrane environment and its associated mechanical constraints during structure prediction. The reconstructed structures of 8WPL and 8S3E had RMSDs of 1.02 and 2.52 Å and TM-scores of 0.996 and 0.983, respectively (Figure 10b).

### 4.4 Assemblies driving cell dynamics

Higher-order protein assemblies organize the cytoskeleton and help coordinate cellular processes such as tumour cell invasion, immune responses and vesicle trafficking [42]. Understanding how the architecture of these assemblies shapes their function could guide the development of therapies that limit tumour invasion or modulate immunity, as well as strategies that harness vesicle trafficking for drug delivery [9]. The Arp2/3 complex nucleates daughter actin filaments on the sides of mother filaments, generating branched networks that contribute to cell movement [11]. Microtubules are polar polymers of *α*/*β*-tubulin that serve as tracks for intracellular transport and form the mitotic spindle [36]. Clathrin triskelia assemble into lattices that curve around budding transport vesicles [37].

IterFold-Dock reconstructed the 21-chain actin–Arp2/3 branch junction (PDB 7TPT) with an RMSD of 1.82 Å and a TM-score of 0.993. The 13-protofilament microtubule (PDB 7QUP) was reconstructed with an RMSD of 2.61 Å and a TM-score of 0.995. The closed D6 clathrin coat (PDB 1XI4), the largest assembly in this set, comprised 216 chains and 183,600 residues and was reconstructed with an RMSD of 31.10 Å and a TM-score of 0.852 (Figure 10c).

Interpreting these comparisons requires considering several details of assembly reconstruction and evaluation. The actin–Arp2/3 branch junction required additional geometric constraints, because the repeating arrangement of actin subunits permits filament extension and allows the branch junction to be positioned at different locations along the mother filament. We therefore specified both filament lengths and the position of Arp2/3 when defining the assembly for comparison with the experimental structure. For the microtubule, we used the experimental lattice [12] to specify protofilament polarity and local extension direction. The reconstruction recovered the overall shape of the closed clathrin cage despite substantial deviations in subunit coordinates. The experimental reference is a C*α* trace at 7.9 Å resolution, limiting the comparison to the overall arrangement of the clathrin subunits.

### 4.5 From assembled structures to physical simulations

Beyond reconstructing the architectures of individual complexes, large-scale assemblies provide a structural foundation for investigating the physical principles underlying their organization and function. The reconstructed structures may serve as starting points for future physical simulations, which could help characterize the stability, conformational dynamics, and interactions of biomolecular assemblies in their cellular environments [9]. Integrating structural reconstruction with physical modeling may therefore offer a broader framework for understanding how molecular interactions give rise to higher-order cellular organization.

## 5 Discussion

In the structural comparisons presented here, IterFold-v0.8 more accurately predicts both the overall docking pose of the antibody and the local geometry of the antibody–antigen interface. In the examples shown in Figure 2, IterFold-v0.8 places the antibody at the experimentally observed epitope and reproduces its orientation more closely than OpenDDE after alignment on the antigen. In the examples shown in Figure 3, both methods identify the correct epitope, but IterFold-v0.8 more closely reproduces the local interface geometry. Accurate local interface geometry helps identify which antibody residues are likely to contact which antigen residues. On FoldBench-AB, IterFold-v0.8 achieves the highest success rates among the evaluated open-source methods at both the acceptable and high-quality DockQ thresholds. For protein–ligand complexes, FoldBench likewise assesses both ligand placement within the pocket and the geometry of local protein–ligand interactions. Under this joint criterion, IterFold-v0.8 also achieves the highest success rate among the evaluated methods in every ligand–pocket similarity bin on Runs N’ Poses.

For *de novo* antibody design, a receptor structure identifies surfaces accessible to a VHH, while structures of candidate complexes show how different designs could engage the same surface. For CXCR6, which lacked an experimental receptor structure at the time of design, IterFold-v1 provided both the receptor and candidate VHH–receptor structures within IterDDE. IterFold-v0.8 served the same role for CCR6, CXCR3, and CXCR4. First-round tests yielded hits against all four targets. Of the 116 designs selected by IterDDE without prior wet-lab screening or optimization, 65 (56.0%) showed binding or weak binding. For CXCR6, 17 of 19 designs bound (89.5%), compared with 1 of 23 (4.3%) in the separate Chai-2 campaign [28]. The CXCR6 result shows that predicted receptor and complex structures can guide the selection of VHHs that bind on first-round testing even when the receptor lacks an experimentally determined structure.

Reconstructing a large assembly requires neighboring interfaces to place shared subunits consistently, because small errors in orientation can accumulate as the assembly grows. IterFold-Dock built each assembly by aligning shared subunits across dimers and trimers predicted by IterFold-v0.8. As additional subunits were incorporated, IterFold-v0.8 was rerun on selected multimers to refine their structures. Through this process of assembly and refinement, IterFold-Dock recovered higher-order architectures from local predictions, including an assembly comprising hundreds of subunits. These reconstructions capture the spatial arrangement of subunits in large cellular assemblies and provide starting coordinates for physical simulations. By combining these coordinates with information on molecular states, concentrations, and interaction kinetics, virtual-cell models can simulate how that arrangement evolves over time [9].

Although IterFold-v0.8, IsoDDE, OpenDDE and other leading models have made substantial progress in predicting the structures of biomolecular complexes, generalization remains a major challenge. Our long-term goal is for IterFold to predict how molecules bind and assemble even when neither the binding mode nor the overall architecture has a close counterpart in the training data. Reliable predictions for such complexes could guide the design of therapeutics against targets whose structures have yet to be determined experimentally and help explain how molecular assemblies carry out cellular functions whose mechanisms remain poorly understood. Achieving this degree of generalization could substantially accelerate research in biomedicine and the life sciences. We close with a line from the Book of Songs that captures the spirit in which we pursue this goal, “As the bone is cut, as the ivory is polished, as the jade is carved, as the stone is ground” (如切如磋, 如琢如磨).

## Acknowledgments

We thank the AlphaFold team for advancing biomolecular structure prediction [1] and the developers of OpenDDE [18], Protenix-v1 [3], OpenFold3-preview2 [23], ESMFold v1 [38] and ESMFold2 [20], Boltz-1 [2] and Chai-1 [4] for making their models available to the research community. We are particularly grateful to the many researchers who have shared the results of their ablation studies, which provided an empirical basis for our architectural choices in IterFold-v0.8 and substantially reduced the time we needed to explore and validate alternative designs.

## Notes

### Competing Interest Statement

The authors have declared no competing interest.

